# Diabetes disrupts colonization resistance to *Klebsiella pneumoniae*, which is reversed by GLP-1 receptor agonism

**DOI:** 10.64898/2026.12.09.772586

**Authors:** Nicole L. Anderson, Katlyn Todd, Valerie Velazquez-Colon, Lindsay E. Sandusky, Jay Vornhagen

**Affiliations:** Department of Microbiology and Immunology, Indiana University School of Medicine, Indiana University, Indianapolis, Indiana, USA; Office of the Vice President for Research and Innovation, Virginia Commonwealth University, Richmond, VA, USA

**Author notes:** Corresponding author: Jay Vornhagen. These authors contributed equally to this work (Nicole L. Anderson, Katlyn Todd). Author order is alphabetical.

## Abstract

Diabetes mellitus increases susceptibility to bacterial infection, but the mechanisms connecting metabolic disease to opportunistic pathogen colonization and subsequent invasive disease remain poorly understood. Because intestinal colonization frequently precedes *Klebsiella pneumoniae* (Kp) infection, we tested whether obesity-associated diabetes disrupts microbiota-mediated colonization resistance. Following oral inoculation, *db/db* mice exhibited increased intestinal Kp abundance compared with non-diabetic controls, and antibiotic-mediated disruption of the gut microbiota abolished this genotype-associated difference. Although pre-colonization microbial communities differed between diabetic and control mice, these differences did not yield a reproducible taxonomic signature associated with Kp abundance. Kp populations progressively expanded by approximately four orders of magnitude in *db/db* mice while remaining comparatively stable in controls. Expansion was accompanied by dissemination to peripheral organs and increased mortality. Measurements of short-chain fatty acids, pH, baseline intestinal inflammation, functional Kp metabolic requirements, and growth in intestinal contents likewise failed to identify a constitutively permissive luminal environment sufficient to explain susceptibility. Moreover, streptozotocin-induced hyperglycemia and short-term diet-induced weight gain were insufficient to reproduce the *db/db* phenotype. Strikingly, treatment with semaglutide, a glucagon-like peptide-1 receptor (GLP-1) agonist, reversed progressive Kp expansion and improved survival despite persistent hyperglycemia, minimal effects on weight gain, and no direct inhibition of Kp growth. Increases in gut inflammation emerged after colonization in *db/db* mice and tracked with increasing Kp density. Together, these findings demonstrate that obesity-associated diabetes destabilizes microbiota-mediated control of intestinal Kp through a dynamic process that is not explained by a single baseline taxonomic or metabolic feature. Pharmacologic restoration by GLP-1 receptor agonism identifies colonization resistance as a therapeutically malleable barrier linking metabolic disease to opportunistic infection.

## Introduction

Diabetes mellitus, marked by hyperglycemia due to immune-mediated destruction of insulin-producing β-cells (T1D) or insulin resistance (T2D), significantly increases infection risk^1–4^ and mortality^5–7^. Over 500 million people worldwide live with diabetes, a number that continues to rise^8^, creating a growing population with heightened susceptibility to infection. Despite the vast impact of diabetes, the mechanisms underlying this increased infection risk remain incompletely understood.

The gut microbiome, a complex community of microbes interacting with each other and their host, plays a key role in “colonization resistance,” which is the exclusion or restricted expansion of pathogens at sites of colonization. This restriction prevents opportunistic pathogen colonization through mechanisms such as nutritional immunity and niche exclusion (reviewed in^9^). Diabetic individuals are more susceptible to colonization by opportunistic pathogens, such as *Staphylococcus aureus* and *Candida albicans*^10, 11^. Colonization is typically the first step in the pathogenesis of opportunists, where microorganisms interact with the host, causing minimal or no damage at the colonization site before spreading to sterile sites where damage occurs^12^. It is thought that opportunists more frequently colonize diabetic individuals because diabetes alters biological processes necessary for colonization resistance (known as dysbiosis^13^). Diabetes is associated with gut dysbiosis as well as altered immune responses and metabolite availability (reviewed in^14, 15^), each of which could impair colonization resistance.

*Klebsiella pneumoniae* (Kp) is a leading opportunistic pathogen whose infections are frequently complicated by antimicrobial resistance (AMR) and high mortality (reviewed in^16^). Kp is the third leading cause of global deaths attributable to bacterial AMR^17^. Kp infections complicated by AMR are associated with high mortality (>50%) and incur extreme healthcare costs^18^. Unfortunately, projections of the future impact of these infections remain grim, with suggestions that the burden of AMR-associated mortality will greatly increase through 2050^19^.

The gut is the primary reservoir for infectious Kp, and Kp gut colonization often precedes infection^20–22^. Additionally, the gut microbiome modulates Kp colonization and, therein, infection risk^23–25^. Strong associations exist between Kp infection and diabetes^26–30^, validating the early observation that many hypervirulent Kp (hvKp) infections occurred in individuals with T2D (reviewed in^31^). Similarly, patients with T2D are at greater mortality risk due to multi-drug resistant Kp (MDR-Kp) than those without T2D^29^. Whether diabetes compromises microbiota-mediated colonization resistance to Kp, and whether this defect can be therapeutically restored, remains unknown.

Both host metabolic physiology and dysbiosis could explain this association. Incretins, especially glucagon-like peptide-1 receptor agonists (GLP-1RAs), provide a clinically relevant perturbation because they alter systemic metabolism and gut physiology and may affect infection outcomes. These drugs mimic the incretin hormone GLP-1, slowing gastric emptying, prolonging gastrointestinal transit, enhancing insulin secretion, and promoting satiety. These effects reduce appetite, decrease food intake, and improve glycemic control, thereby mitigating key consequences of diabetes. Importantly, there are emerging human studies that suggest a protective effect of GLP-1RAs against infection^32, 33^; however, the effects of GLP-1RAs on susceptibility to infection remain poorly defined.

Here, we undertook a study to determine whether diabetes impacts Kp colonization. Using the *db/db* mouse model, which phenocopies obesity-induced diabetes, we found that *db/db* mice exhibit colonization resistance failure, leading to increased colonization density and disseminated infection. Interestingly, GLP-1RA treatment restored colonization resistance and survival without correcting hyperglycemia or weight gain, identifying a previously unrecognized connection between incretin therapy and resistance to opportunistic pathogen colonization.

## Results

### *db/db* mice are more susceptible to Kp gut colonization in a microbiome-associated manner

A commonly used diabetes model is the BKS.Cg-*Dock7^m^*+/+*Lepr^db^*J (*db/db*) mouse, which has a mutation in the leptin receptor (*LEPR*). This mutation causes hyperphagia, leading to morbid obesity and atrophy of pancreatic β-cells, phenocopying T2D. This phenotype develops rapidly (onset 4-8 weeks) and is stable for at least 20 weeks^34^.

To determine if *db/db* mice are more susceptible to colonization, we used an oral gavage model of gut colonization^24, 35, 36^. To this end, we inoculated *db/db* or *db/+* mice with 10^8^ colony forming units (CFU) of the Kp strain KPPR1^37^. Two days post-inoculation, mice were euthanized, and Kp density was measured in the cecum. *db/db* mice exhibited higher cecal Kp loads compared to heterozygous controls (**Figure 1A**), indicating an increased susceptibility to colonization.

**Figure 1.**
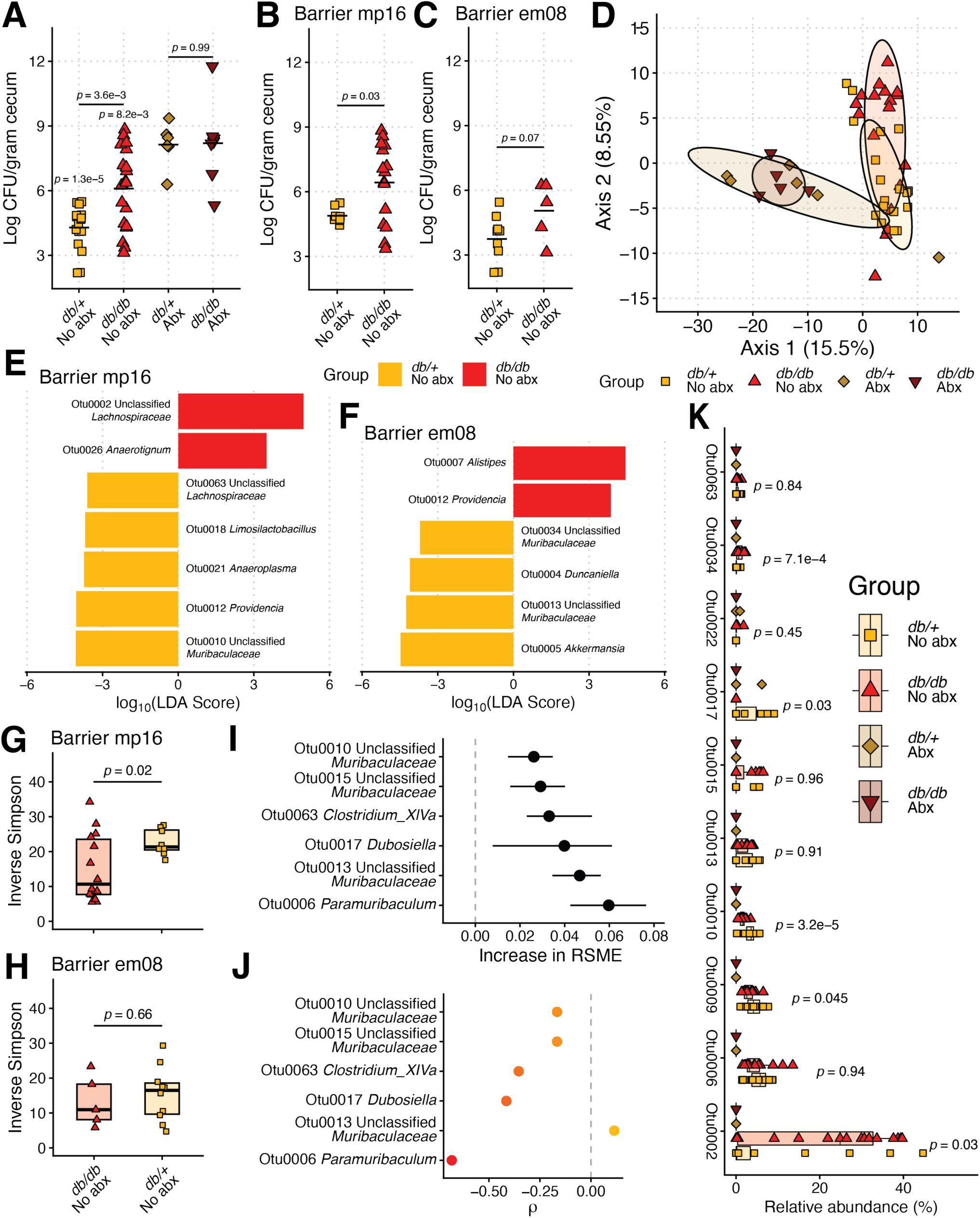
Diabetes enhances Kp gut colonization in a microbiome-dependent manner. BKS.Cg-*Dock7^m^* +/+ *Lepr^db/db^*/J mice (“*db/db*”) and BKS.Cg-*Dock7^m^* −/+ *Lepr^db/+^*/J (“*db/+*”) were orally inoculated with 10^8^ CFU of KPPR1 with (N = 6-8 per group) and without (N = 17-20 per group) pre-administration of 0.5 g/L ampicillin via drinking water for four days. Cecal bacterial burden was enumerated 48 hours post-inoculation (**A**) and stratified by barrier of origin (mp16, **B**; em08, **C**). Pre-inoculation fecal pellets were subjected to 16S rRNA gene sequencing to determine differences in fecal microbiome community structure. Robust Aitchison distance was used to assess the difference in β-diversity between groups (**D**). Linear discriminant analysis (LDA) effect size was used to identify differentially abundant (absolute log_10_(LDA score) > 3.5, *p-*value < 0.05) between *db/db* and *db/+* mice without antibiotic administration stratified by barrier of origin (mp16, **E**, em08, **F**). Inverse Simpson α-diversity indices were calculated for *db/db* and *db/+* mice without antibiotic administration stratified by barrier of origin (mp16, **G**, em08, **H**). Elastic net regression (**I**) and Spearman correlation (**J**) were used to determine top features correlated with the cecal Kp loads of *db/db* and *db/+* mice without antibiotic administration using OTUs as input data. Root-mean-square deviation was determined by iterating a regularized logistic regression model 100 times using 100 test data sets consisting of a random subset of samples (80%) to predict genotype status. Circles on the left graph indicate median increase in model root-mean-square deviation importance upon inclusion of each OTU in the model, and bars represent the interquartile range from 100 model iterations. Relative abundances of OTUs that were differentially abundant between *db/db* and *db/+* fecal microbiomes or highly important features for classification of genotype status using regularized logistic regression were summarized (**K**). For **A-D**, **G-H**, and **K**, each datapoint represents a single animal, lines indicate dataset means, boxes represent IQR, and *p*-value indicates the Tukey post-hoc test following one-way ANOVA. For **I**, symbols represent the median and error bars represent the IQR.

One advantage to the Kp oral gavage model is that mice can be experimentally colonized without disruption of the native gut microbiome to permit niche access. Thus, antibiotic-induced dysbiosis can be used to determine if a given phenotype is dependent on the native gut microbes. Interestingly, antibiotic-treated *db/db* and *db/+* mice exhibited equal cecal Kp loads (**Figure 1A**). This indicates that the susceptibility of *db/db* mice to Kp colonization is associated with an intact microbiome, as antibiotic treatment ablates the difference between *db/db* and *db/+* colonization.

While inbreeding reduces genetic variability in experimental mice, it does not eliminate microbiome variability^38, 39^. Factors such as vendor, barrier (room in vendor facility), sex, age, and strain background influence the gut microbiome. In anticipation of a microbiome-associated difference, we sourced *db/db* and *db/+* mice from two different barriers, mp16 and em08, for our initial colonization experiments. Stratification of mice from their barriers of origin supported a microbiome-associated phenotype, in that the mice from mp16 exhibited generally higher cecal Kp loads than em08, though enhanced *db/db* susceptibility to Kp colonization was agnostic of barrier of origin, as *db/db* mice from both barriers exhibited higher cecal Kp loads compared to *db/+* controls (**Figure 1B-C**). Together, these data indicate that *db/db* mice are more susceptible to Kp gut colonization in a microbiome-associated manner.

### Distinct *db/db* microbial communities lack a reproducible taxonomic signature of Kp susceptibility

To assess differences in community structure between *db/db* and *db/+* gut microbial communities from **Figure 1A**, we employed 16S rRNA sequencing to analyze pre-inoculation fecal communities (**Figure 1D**). When comparing all *db/db* and *db/+* samples, the barrier of origin was the most explanatory variable in our metadata (38.7% of variance explained), followed by genotype (7.0% of variance explained), and biological sex (1.9% of variance explained). Stratification of samples by barrier of origin resulted in genotype being the most explanatory variable for both barriers (mp16: 15.1% of variance explained, em08: 42.7% of variance explained). Gut community structure differed significantly between *db/db* and *db/+* mice within each barrier (mp16: *p*-value = 0.043, em08: *p*-value = 0.0019; PERMANOVA, 1,000 permutations, **Supplementary Figure 1**). These data support barrier-dependent differences in gut community structures between the *db/db* and *db/+* genotypes that are associated with differential susceptibility to Kp colonization.

We next interrogated aspects of gut community structure that drive differences between *db/db* and *db/+* mice. First, we used linear discriminant analysis to determine which operational taxonomical units (OTUs) were enriched in each barrier-genotype combination. No OTU was consistently enriched in each barrier-genotype combination (**Figure 1E-F**), providing no reproducible taxonomic correlate of susceptibility. Next, we assessed sample α-diversity. *db/db* mice exhibited significantly lower α-diversity, as measured by Inverse Simpson index, compared to *db/+* mice in mp16 (**Figure 1G**) but not in em08 (**Figure 1H**). These data indicate that while there are significant differences between gut community structure between *db/db* and *db/+* mice, there are no obvious ecological associations that explain increased susceptibility to Kp colonization.

Finally, we turned to a machine learning-based approach to identify taxa predictive of Kp colonization density. To this end, we used a supervised elastic net-based approach, wherein Kp cecal density (log_10_ CFU/g) values were predicted based on OTU relative abundance. We identified six taxa wherein exclusion from the training dataset yielded an increase in RMSE >0.025 (**Figure 1I**). The OTU with the strongest association with gut density (Otu0006) only yielded an increase in RMSE of ∼0.06, indicating that this and all weaker associated features are only poorly predictive of Kp gut density.

Only three taxa identified as important features by elastic net regression were also enriched in at least one of the four genotype-barrier combinations (Otu0010, Otu0013, and Otu0063, **Figure 1E-F**). This limited overlap suggests that while multiple taxa are associated with colonization status, relatively few contribute unique predictive information after accounting for correlations among community members. The remaining LEfSe-associated taxa likely represent components of broader ecological shifts rather than independent predictors of Kp abundance.

Taxa identified as important features by elastic net regression exhibited different correlative relationships to Kp density, where three were negatively correlated and two were positively correlated with gut density (**Figure 1J**). One OTU (Otu0063) was not strongly correlated with Kp density, suggesting interactions with other taxa that influence Kp gut colonization. Of these taxa, the relative abundance of Otu0010 and Otu0017 were significantly different between *db/db* and *db/+* mice (**Figure 1K**), wherein their negative correlations with Kp density can be explained by enrichment in *db/+* mice, which exhibit lower Kp density (**Figure 1A**).

Together, these analyses indicated that Kp susceptibility is associated with an intact microbial community but is not associated with a reproducible taxonomic signature, prompting us to test whether distinct communities converge on altered colonization-resistance functions.

### *db/db* mice are more susceptible to colonization resistance failure

Given our findings that *db/db* mice exhibit higher gut loads than *db/+* mice in a short-term colonization experiment, we next tested the long-term consequences of this susceptibility. Given that the *db/+* mice exhibited similar historical colonization loads to *+/+* mice (WT C57BL/6J)^24, 35, 36^ in our initial experiments, we used *+/+* mice for these experiments to act as an independent non-diabetic control comparison to measure the longitudinal phenotype. To this end, we inoculated *db/db* and *+/+* mice with 10^8^ CFU of KPPR1 and monitored colonization loads for 7 days. The initial fecal load was similar between both genotypes early in the experiment; however, *db/db* mice fecal loads gradually rose throughout the experiment, whereas *+/+* mice fecal loads remained stable at roughly the initial colonization density (**Figure 2A**). These data indicate that colonization resistance fails in *db/db* mice, though to assess this more explicitly, we normalized fecal loads to day 1 of the experiment. This analysis demonstrates that fecal Kp loads expand ∼10,000 fold by the end of the experiment in *db/db* mice, whereas they expanded only ∼10 fold in *+/+* mice (**Figure 2B**). Collectively, these data demonstrate that *db/db* mice are more susceptible to colonization resistance failure.

**Figure 2.**
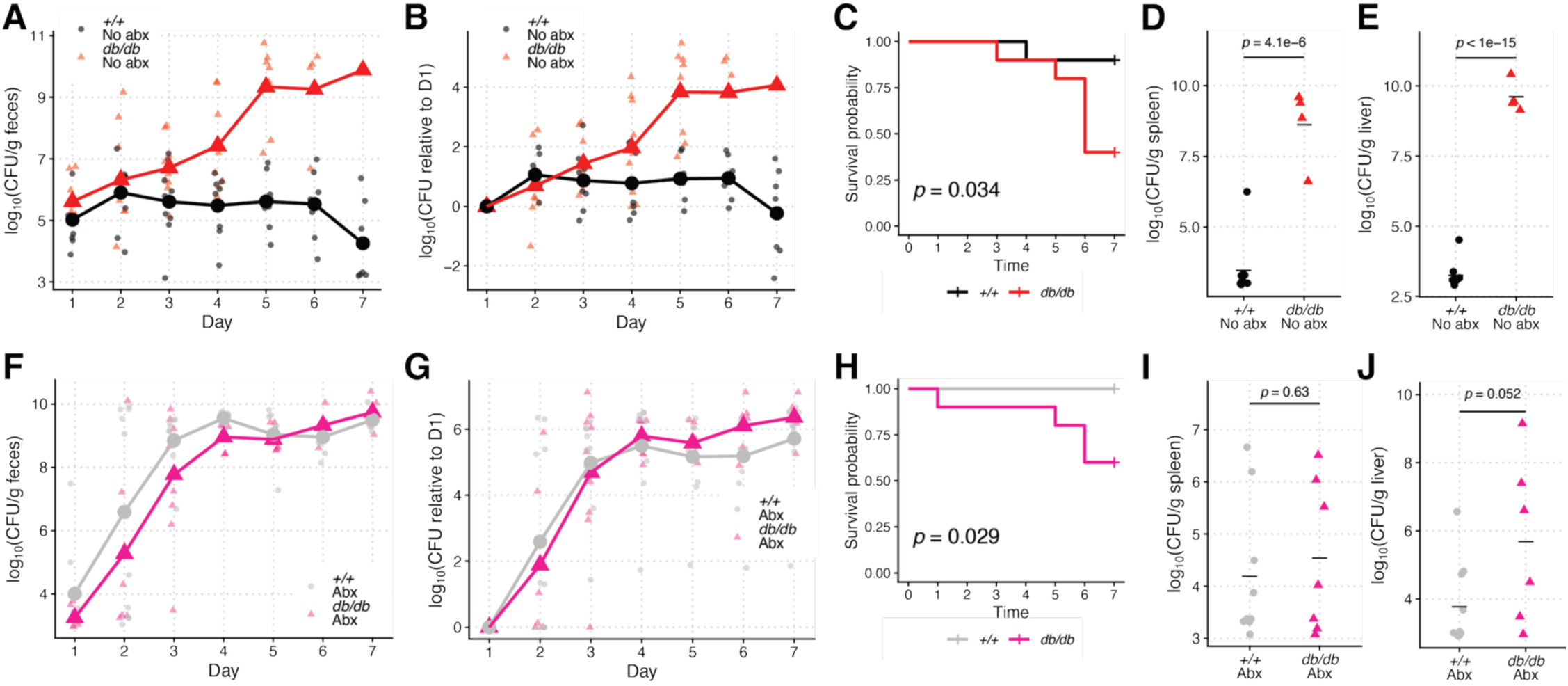
Colonization resistance in *db/db* mice fails and is associated with increased mortality. *+/+* and *db/db* mice were orally inoculated with 10^8^ CFU KPPR1 and fecal density (**A**), colonization resistance (fecal density normalized to day 1, **B**), and survival (**C**) was monitored daily for 7 days (N = 10/group). At each endpoint, the spleen (**D**) and liver (**E**) were collected, and organ density was measured. Additionally, *+/+* and *db/db* mice were treated with antibiotics (0.5 g/L ampicillin and 1.0 g/L neomycin for 4 days, then 0.5 g/L ampicillin for 3 days) prior to oral inoculation with 10^8^ CFU KPPR1 (N = 10/group). Fecal density (**F**), colonization resistance (fecal density normalized to day 1, **G**), and survival (**H**) was monitored daily for 7 days. At each endpoint, the spleen (**I**) and liver (**J**) were collected, and organ density was measured. For **A-D**, **D-E**, **F-G**, and **I-J**, each data point represents an individual sample, large symbols and lines represent the dataset means, and *p*-values indicate Student’s *t-*test. For **C** and **H**, Log-Rank Test was used to test differences in survival.

### *db/db* mice are more susceptible to disseminated infection

It is established that, in humans, Kp gut density is associated with infection^23, 25^. Given that *db/db* mice exhibit a high degree of gut Kp expansion due to loss of colonization resistance, one would expect that these mice also exhibit increased risk of infection. Traditionally, healthy C57BL/6J mice exhibit very low mortality (<10%) when colonized by KPPR1, and it is unclear if this mortality is due to technical aspects of inoculation (tissue damage due to gavage, accidental aspiration of the inoculum, etc.) or due to disseminated infection. Interestingly, *db/db* mice exhibit significantly higher mortality than *+/+* mice (**Figure 2C**). We quantified Kp loads in peripheral organs from available moribund mice or those that survived the full experiment, and observed higher Kp loads in the spleen and liver of *db/db* mice (**Figures 2D-E**). These data show that *db/db* mice are more susceptible to disseminated infection that originates in the gut, which is commensurate with our observations regarding colonization resistance failure.

### Antibiotic-induced disruption of the gut microbial community fails to restrict or exacerbate *db/db* mice susceptibility to Kp

Our finding that disruption of the gut microbial community by antibiotics reversed the *db/db*-dependent colonization phenotype (**Figure 1A**) suggested that this treatment would yield similar gut densities; however, we wanted to test if there were microbiome-dependent effects on survival. Antibiotic treatment is expected to heavily disrupt colonization resistance, and indeed, we observed rapid expansion of Kp in the gut irrespective of genotype (**Figure 2F-G**). Interestingly, antibiotic treatment of *db/db* mice did not yield a protective or harmful effect compared to non-antibiotic treated *db/db* mice (**Figure 2H**). Of note, the finding that +/+ mice were not susceptible to increased mortality risk comports with previous findings using this colonization model, wherein antibiotic treatment leads to an increase in Kp gut density but does not increase mortality^24^. Moreover, Kp quantification from peripheral organs from available moribund mice or those that survived the full experiment yielded no difference between spleen load but an increased liver load in *db/db* mice (**Figure 2I-J**). Interestingly, peripheral organ Kp density appeared lower in antibiotic treated *db/db* mice. Stratification of Kp colonization density by the day prior to death yielded a stronger positive correlation between Kp gut density and time in antibiotic-free mice (ρ = 0.83, *p* < 1e-4) compared to antibiotic-treated mice (ρ = 0.61, *p* = 0.017). Of note, Kp gut density in antibiotic-free mice gradually increased prior to death, whereas there is an early expansion followed by a high-density plateau in antibiotic-treated mice (**Supplemental Figure 2**). These results indicate differing dissemination patterns in *+/+* and *db/db* mice, wherein loss of colonization resistance in *db/db* mice leads to high Kp gut density followed by dissemination. Conversely, antibiotic-induced loss of colonization resistance in *+/+* mice does not result in immediate dissemination. In combination with the microbiome-associated colonization phenotype (**Figure 1**), these results indicate that the gut microbial community partially contributes to the susceptibility of *db/db* mice to disseminated infection.

### Streptozotocin-induced hyperglycemia and short-term diet-induced weight gain are insufficient to replicate *db/db* susceptibility

We next turned to physiological aspects of the *db/db* mouse that may drive the loss of colonization resistance. First, we tested the impact of physiological elements of diabetes via streptozotocin treatment, which is a well-established method of chemical ablation of insulin-producing β-cells. As the *db/db* mouse strain we used for the prior experiments was generated in the C57BLKS/J background, we used WT C57BLKS/J mice to ensure that genetic background was not a confounder in these experiments. Streptozotocin treatment did not induce colonization resistance failure (**Supplementary Figure 3A-B**), nor did it lead to increased mortality (**Supplementary Figure 3C**).

Next, we tested the effects of weight gain experienced by *db/db* mice on colonization resistance failure. To this end, we fed WT C57BLKS/J mice a 60% or 10% kcal fat diet. Control *db/db* mice were also fed a 10% kcal fat diet matched to all other dietary inputs to control for the effects of diet change on the gut microbiome. Experimental diets were administered for four weeks to induce weight gain without inducing diabetes. WT C57BLKS/J mice fed a 60% kcal fat diet gained more weight over the course compared to those fed a 10% kcal fat diet (**Supplementary Figure 4A**). Yet, mice fed 60% or 10% kcal fat diet exhibited similar gut colonization loads and similar mortality (**Supplementary Figure 4B-D**). This suggests that the weight gain exhibited by *LEPR* mutation induced hyperphagia does not drive colonization resistance failure. Supporting this conclusion, *db/db* mice fed a 10% kcal fat diet still exhibited colonization resistance failure and higher mortality than the WT C57BLKS/J mice fed a 10% kcal fat diet (**Supplementary Figure 4B-D**). Together, these data indicate that the tested physiological aspects of diabetes do not drive the loss of colonization resistance. Thus, we turned our attention toward baseline differences in factors associated with colonization resistance.

### Baseline microbiome-mediated colonization resistance factors do not explain enhanced *db/db* susceptibility to Kp colonization

Despite no obvious taxonomical signature being associated with the susceptibility of *db/db* mice to Kp colonization, it may be that functional signatures are more explanatory. Indeed, mice exhibit enrichment and association of certain taxa that may have important function consequences. For example, the *db/db* mice from barrier mp16 are enriched with Otu0002 “Unclassified Lachnospiraceae” (**Figure 1E**). The consensus sequence assigned to Otu0002 most closely aligns with *Fusimonas intestini* (99.21% identity). Interestingly, *F. intestini* is associated with obesity and diabetes in both mice and humans and modulates the gut metabolome through the overproduction of long-chain fatty acids (LCFAs)^47, 48^. Conversely, OTUs Otu0006, Otu0010, Otu0013, and Otu0015 are from family Muribaculaceae (**Figures 1E-F, I-K**). Muribaculaceae are associated with a healthy gut microbiome and are important producers of short-chain fatty acids (SCFAs)^49–51^. SCFAs under low pH conditions can restrict Kp growth by causing intracellular acidification and reducing membrane potential and can be used to reduce Kp gut density when the microbiota is heavily disrupted by antibiotics^52, 53^. These findings suggest a link between diabetes-associated dysbiosis and enhanced Kp colonization, wherein the *db/db* mice have dysregulated gut colonization resistance factors, potentially leading to higher Kp density.

To evaluate the presence of these functional signatures at baseline, we measured fecal SCFA concentrations in the fecal slurries of *db/db* and +/+ mice. We did not detect any significant differences in butyrate or propionate concentrations, although acetate was modestly reduced in *db/db* feces (**Figures 3A-C**). Nonetheless, it may be the case that both mouse genotypes contain similar gut FA levels but differ in pH, which would change the restrictive potential of gut SCFAs. To test this, we measured the pH of the same fecal contents in which we measured SCFAs. The fecal pH was significantly lower in *db/db* compared to *+/+* mice (**Figure 3D**). These results would suggest a more restrictive environment in the *db/db* mice, which would contradict our colonization resistance phenotypes. Importantly, the fecal pHs measured in both genotypes were more basic than what is necessary to restrict Kp growth in an SCFA-dependent manner (pH ≤ 5.75)^24^. These data indicate that the measured SCFA and pH differences are not explanatory for the difference between *db/db* and *+/+* mice.

**Figure 3.**
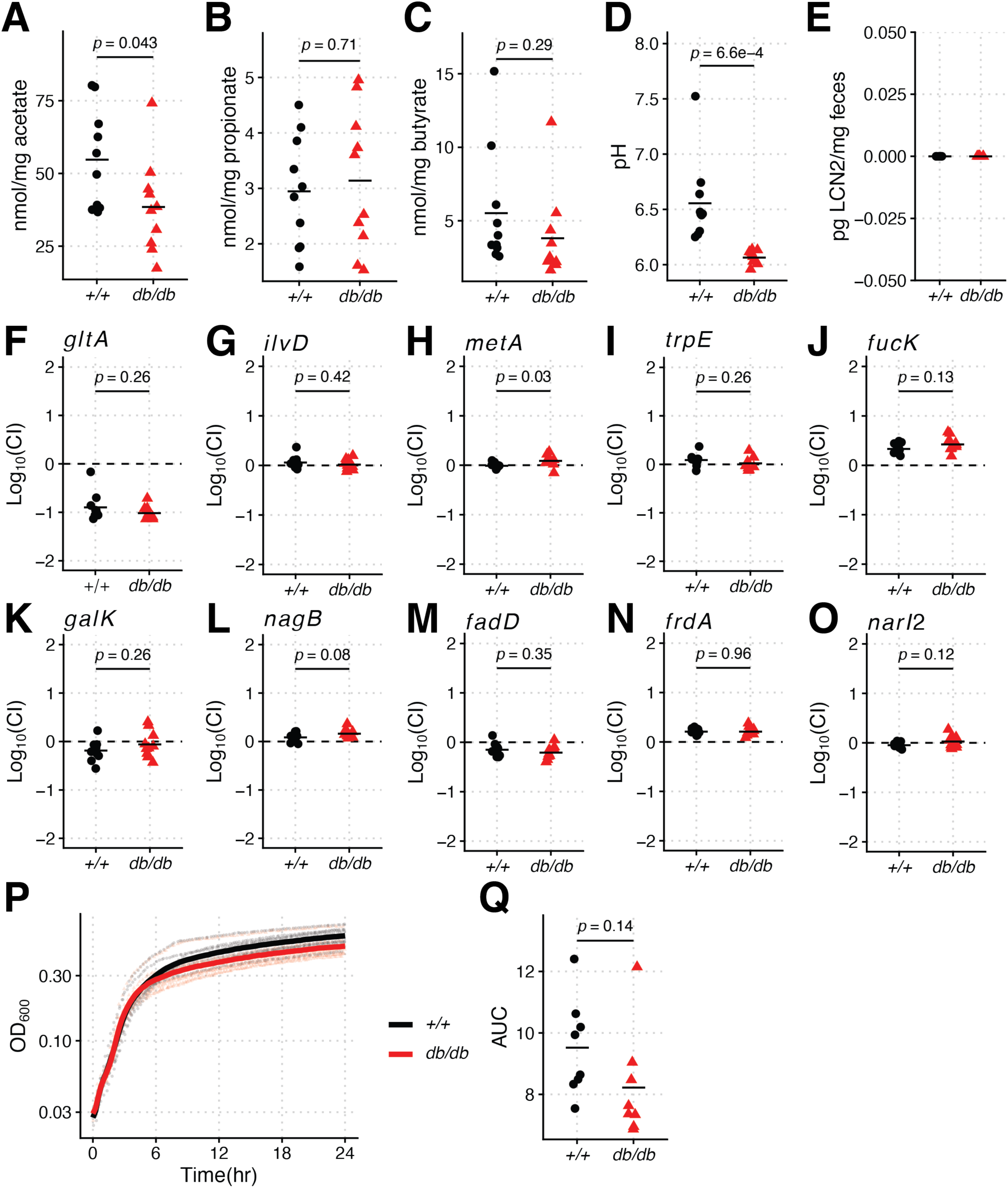
Baseline colonization resistance factors do not explain the difference between *+/+* and *db/db* colonization phenotypes. Fecal pellets from *+/+* and *db/db* mice were collected daily for a week from individual mice (N = 10/group), then pooled per mouse and homogenized in sterile water. Acetate (**A**), propionate (**B**), butyrate (**C**), pH (**D**), and LCN2 (**E**) were measured from these fecal slurries. For **A-E**, each data point represents an individual mouse slurry, lines represent the dataset means and *p*-values indicate Student’s *t-*test. Then, large intestinal contents (LIC) were collected from *+/+* and *db/db* mice, homogenized in sterile saline, and filter sterilized (N = 8/group). This homogenate was inoculated with a 1:1 mix of KPPR1S and the *gltA* (**F**), *ilvD* (**G**), *metA* (**H**), *trpE* (**I**)*, fucK* (**J**), *galK* (**K**)*, nagB* (**L**), *fadD* (**M**), *frdA* (**N**), and *narI2* (**O**) mutants. These competitions were incubated anaerobically for 24 hours, and the resulting output was summarized as a competitive index Log_10_([output mutant CFU]/[output WT CFU]/[input mutant CFU]/[input WT CFU]). For **F-O**, each data point represents an individual mouse, lines represent the dataset means and *p*-values indicate Student’s *t-*test. Finally, KPPR1 was inoculated in LIC homogenate from *+/+* and *db/db* mice (N = 8/group), growth was measured over 24 hours (**P**), and summarized as area under the curve (AUC, **Q**). For **P-Q**, each data point represents an individual mouse, lines represent the dataset medians (**P**) or means (**Q**), and *p*-values indicate Student’s *t-*test.

Then, we tested for differences in baseline gut inflammation between *db/db* and *+/+* mice. Gut inflammation can lead to release of alternative electron acceptors which are associated with Enterobacteriaceae gut growth^40, 41^. To this end, we measured fecal Lipocalin 2 (LCN2), which is a common marker of gut inflammation and an important innate immune mediator that responds to Kp^35^. We did not detect any LCN2 in either *db/db* or *+/+* samples at baseline (**Figure 3E**).

Finally, we aimed to characterize the metabolic milieu of the gut to determine whether differences in nutrient or respiratory substrate availability could explain the loss of colonization resistance. To this end, we used a panel of Kp metabolic mutants selected to interrogate distinct classes of luminal resources. The *gltA*, *ilvD*, *metA*, and *trpE* mutants impose biosynthetic requirements that can report effective extracellular availability of glutamate-family amino acids, branched-chain amino acids, methionine, and tryptophan, respectively (**Figures 3F-I**). *fucK*, *galK*, and *nagB* disrupt utilization of fucose, galactose, and amino sugars (**Figures 3J-L**), while *fadD* interrogates utilization of exogenous long-chain fatty acids (**Figure 3M**). Finally, *frdA* and *narI2* were used to interrogate fumarate- and nitrate-associated respiration, respectively (**Figure 3N-O**). Together, this panel provides functional readouts of several major nutrient and respiratory pathways that could distinguish the intestinal environments of *db/db* and *+/+* mice. We detected fitness defects for the *gltA* and *fadD* mutants; however, these effects were independent of genotype. The only genotype-dependent fitness effect we observed was for *metA*, though disruption of *metA* did not yield a fitness defect. Collectively, the tested pathways did not reveal a consistent genotype-specific difference in luminal nutrient or respiratory support of the gut of *db/db* mice compared to *+/+* mice.

Our results led us to predict that Kp growth would be similar in large intestinal contents (LIC) of *db/db* compared *+/+* mice. To test this prediction, we collected LIC from both *db/db* and *+/+* mice, filter sterilized it, then normalized it to total protein content. The resulting sample was used as Kp growth medium. As predicted, Kp growth was similar between *db/db* and *+/+* samples (**Figure 3**). These findings suggested that *db/db* susceptibility is not driven by a baseline permissive luminal environment but instead may emerge through processes requiring the intact community, the host, or their response to colonization.

### GLP-1RA treatment protects *db/db* mice from colonization resistance failure and mortality

In the absence of an obvious colonization resistance factor that fails in *db/db* mice, we turned our attention to identifying means of reversing this phenotype. Given that more 40% of all individuals with diabetes are being treated with glucagon-like peptide-1 receptor agonists (GLP-1RAs)^42^, we aimed to test its effects on colonization resistance.

To determine if such a treatment would restore colonization resistance, we treated *db/db* mice with GLP-1RA or vehicle. GLP-1RA-treated mice exhibited a very modest reduction in weight gain, a small reduction in non-fasting blood glucose that remained above the diabetes threshold (>200 mg/dL), and no change in insulin (**Supplementary Figure 5A-C**). Despite minimal effects on weight gain and persistent hyperglycemia, GLP-1RA treatment restored colonization resistance. Interestingly, Kp CFU were initially higher in GLP-1RA-treated mice, but rapidly decreased (**Figure 4A**). This resulted in a robust colonization resistance (**Figure 4B**), and consequently, this reversal of Kp expansion was accompanied by improved survival (**Figure 5B**). Importantly, semaglutide exhibited no direct bactericidal effects on Kp (**Supplementary Figure 6**). Thus, we concluded that GLP-1RA treatment restores colonization resistance in *db/db* mice.

**Figure 4.**
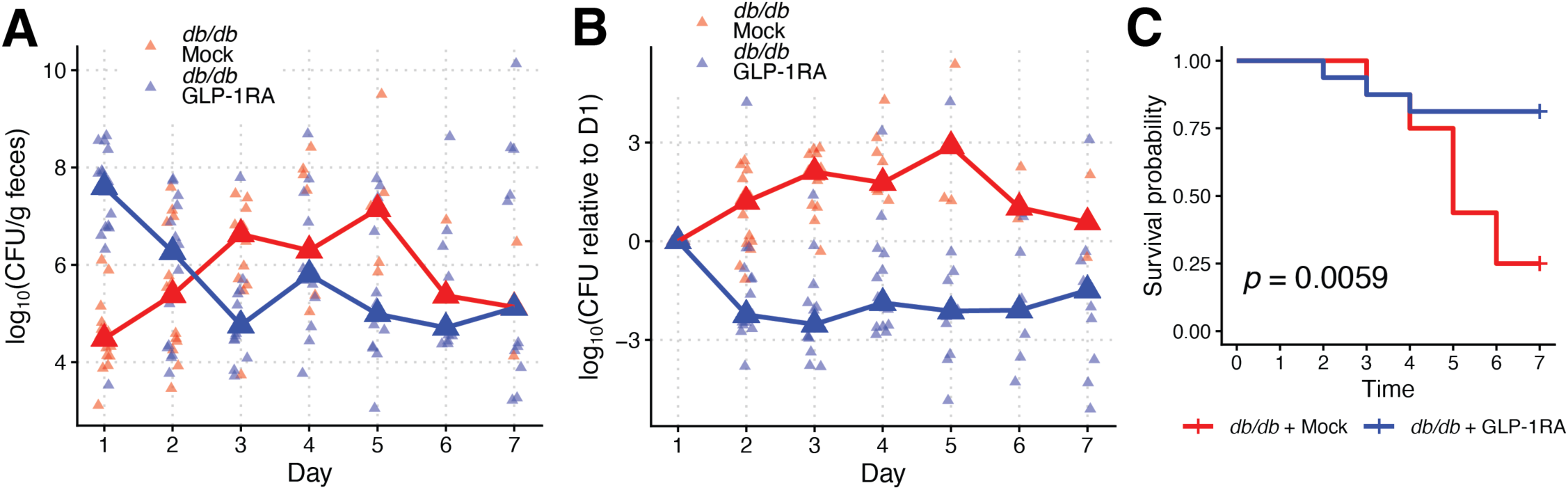
GLP-1RA treatment restores colonization resistance in *db/db* mice. *db/db* mice were mock or GLP-1RA (semaglutide, 0.3 mg/kg [73 nmol/kg]) treated twice weekly for 4 weeks (N = 20/group). Then 10^8^ CFU KPPR1 was orally inoculated, and fecal density (**A**), colonization resistance (fecal density normalized to day 1, **B**), and survival (**C**) was monitored daily for 7 days. GLP-1RA treatment continued following Kp inoculation. For **A-B**, each data point represents an individual sample and large symbols and lines represent the dataset means. For **C**, Log-Rank Test was used to test differences in survival.

**Figure 5.**
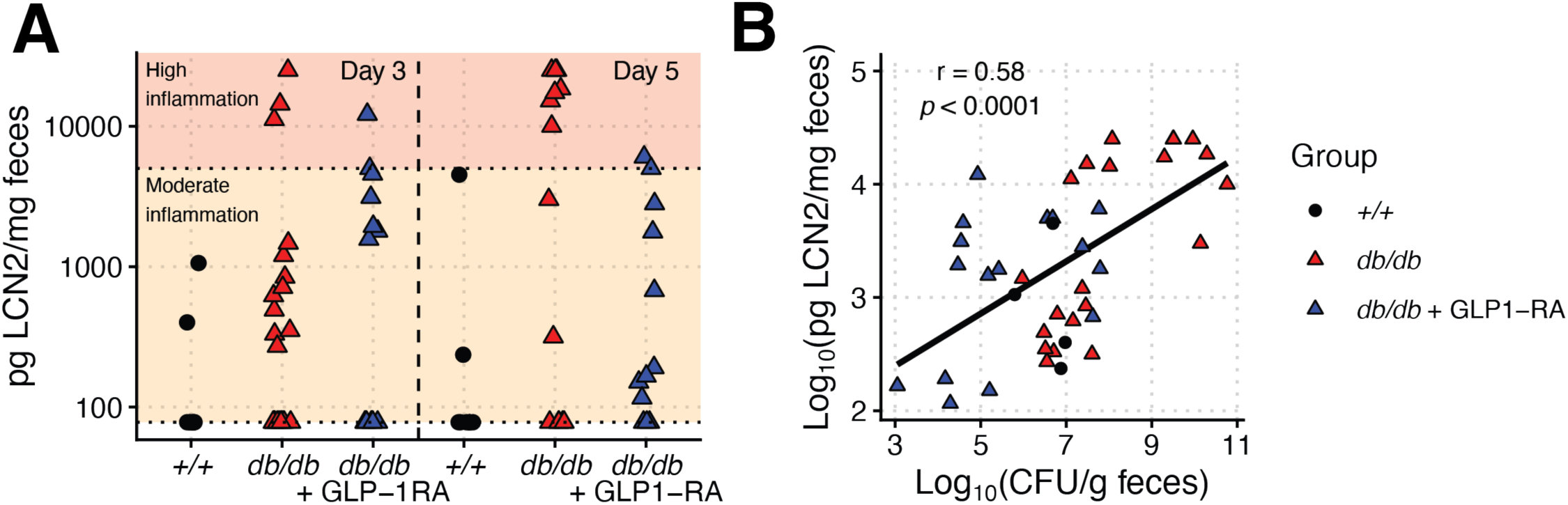
The post-inoculation *db/db* gut is more inflamed than the *+/+* gut. Lipocalin-2 was measured from post-Kp-inoculation fecal pellets from mice in Figure 2A and Figure 4A (**A**) and correlated with gut density (Spearman, **B**). Gut inflammation was binned as “high inflammation” (>5,000 pg LCN2/mg feces), “moderate inflammation” (78-5,000 pg LCN2/mg feces), and “low inflammation” (LCN2 below detection/quantification limit [<78 pg/mg]). The analytical range of this assay was 78-25,000 pg LCN2. Each data point represents an individual sample, and in **B**, Day 3 and Day 5 data are combined, excluding samples in which LCN2 was not detected.

### Susceptibility to Kp dissemination emerges after initial colonization

Our findings suggested that the microbiota and host make separable contributions to disease progression. Microbiota-mediated colonization resistance constrains Kp expansion within the gut, whereas host physiology may determine whether colonization progresses to dissemination. Importantly, we identified few baseline features that distinguished the intestinal environments of *db/db* and control mice, suggesting that susceptibility may emerge dynamically after colonization rather than reflect a constitutively altered gut state. We therefore examined intermediate time points spanning the period in which the survival curves began to diverge and measured fecal LCN2 as a marker of the developing intestinal inflammatory response. This approach allowed us to test whether *db/db* mice transition into a distinct inflammatory state as colonization progresses toward disseminated disease.

Post-inoculation intestinal inflammation progressively diverged between diabetic and WT mice (**Figure 5A**). At day 3, untreated *db/db* mice had a median LCN2 concentration of 271 pg/mg feces (IQR, 78-776), compared with 78 pg/mg (IQR, 78-1,936) in GLP-1RA-treated *db/db* mice and 78 pg/mg (IQR, 78-78) in WT controls. Given the heterogeneity of the LCN2 response from sample to sample, we binned samples as “high inflammation” (>5,000 pg/mg), “moderate inflammation” (78-5,000 pg/mg), and “low inflammation” (LCN2 below detection/quantification limit [<78 pg/mg]). Inflammation severity did not differ between GLP-1RA-treated and untreated *db/db* mice by ordinal logistic regression (OR = 0.96, 95% CI 0.2-3.42, *p* = 0.943), while WT mice showed a nonsignificant trend toward lower inflammation severity (OR = 0.22, 95% CI 0.039-1.24, *p* = 0.086). Analysis of the continuous LCN2 measurements likewise found no overall group difference at day 3 (Kruskal-Wallis *p* = 0.181). However, by day 5, LCN2 concentrations increased substantially in untreated *db/db* mice to a median of 3,006 pg/mg (IQR, 78-18,452), compared with 179 pg/mg (IQR, 107-2,026) in GLP-1RA-treated *db/db* mice and 78 pg/mg (IQR, 78-78) in WT controls. Correspondingly, 46% of untreated *db/db* mice exhibited high inflammation at day 5, compared with 17% of GLP-1RA-treated mice and none of the WT mice. WT mice therefore had significantly lower odds of occupying a higher inflammation category than untreated *db/db* mice (OR = 0.081, 95% CI 0.012-0.56, *p* = 0.011). Although GLP-1RA treatment shifted both LCN2 concentrations and the distribution of inflammation categories toward lower values, the treatment effect remained nonsignificant in the ordinal model (OR = 0.57, 95% CI 0.13-2.40, *p* = 0.439). Consistent with the substantial within-group variability, the overall comparison of continuous LCN2 concentrations at day 5 approached but did not reach significance (Kruskal-Wallis *p* = 0.056). LCN2 concentrations positively correlated with Kp density (**Figure 5B**), suggesting that LCN2 secretion is in response to Kp. Collectively, these data support a model in which host inflammatory differences emerge after colonization as disease progresses.

## Discussion

Collectively, our findings support a model in which diabetes increases susceptibility to opportunistic infection by disrupting the processes that normally constrain pathogen expansion within the gut reservoir. Importantly, our data distinguish high intestinal pathogen burden from the downstream consequences of the host context. Disruption of the microbiota was sufficient to permit rapid Kp expansion in both diabetic and non-diabetic mice, yet high-density colonization alone did not reproduce the susceptibility to dissemination observed in *db/db* mice. Conversely, *db/db* mice developed progressive Kp expansion, enhanced post-colonization inflammation, dissemination, and mortality, suggesting that microbiota-mediated control of growth and host control of progression to invasive disease represent related but separable barriers to infection. The ability of semaglutide to restore colonization resistance and survival without correcting the major metabolic abnormalities of diabetes further demonstrates that these protective barriers remain therapeutically malleable. Thus, diabetes-associated infection susceptibility may not reflect a chronically dysbiotic or nutrient-rich gut, but failure of a dynamic host-microbiota system to maintain control of an opportunistic pathogen after colonization has occurred.

Our data suggest a two-stage working model of colonization resistance failure in *db/db* mice. At early stages of colonization (days 1-3), we observed that colonization density was initially similar between *db/db* and *+/+* mice, followed by a gradual increase in Kp density in the *db/db* background. This indicates that the first stage of colonization resistance failure is attributable to an underlying *db/db*-associated state that weakens microbiota-mediated control of Kp expansion. Interestingly, our data show that no established mechanism of colonization resistance greatly differs at baseline between genotypes, which supports the findings that initial colonization density is similar. The pleiotropic effects of the LEPR mutation may offer some clues as to the underlying mechanism that leads to colonization resistance failure. Given that we did not observe any substantial effects of streptozotocin or HFD treatment, we hypothesize that the first stage of colonization resistance failure is independent of the T2D-like phenotype. In addition to this phenotype, the *db/db* mice exhibit hyperphagia and altered gut motility due to disrupted leptin signaling. Recently, studies have suggested that increased gut transit can drive loss of colonization resistance by rapid displacement of protective commensals^43^. Thus, it may be the case that increased gut motility exhibited by *db/db* mice results in increased Kp access to niches vacated by protective commensals. Additionally, fasting protects mice from enteric infection by modulating gut physiology^44^. Hyperphagia may drive loss of colonization resistance to Kp by manipulating similar aspects of gut physiology or by directly providing greater access to diet-derived nutrients. These leptin-dependent aspects of colonization resistance, especially at early stages of Kp colonization, remain a rich avenue of future exploration.

The second stage of colonization resistance failure occurred after the founding Kp population expanded (days 4-7). This stage was associated with an increase of intestinal inflammation that was not detected at baseline. Given that these timepoints were associated with mortality, the second stage may be associated with Kp invasion of intestinal tissues and/or dissemination to peripheral organs. This raises the possibility of an inflammatory feed-forward mechanism that amplifies an initially modest defect in colonization resistance. Potential mechanisms include inflammation-associated changes in intestinal redox state, leading to increased alternative electron-acceptor or nutrient availability^13^, or by creating a seeding mechanism, wherein tissue-associated or disseminated Kp can continuously re-seed the gut^45^, thereby exacerbating loss of colonization resistance. Given that diabetes greatly inhibits the efficacy of bacterial clearance mechanisms, this stage may represent a leptin-dependent, diabetes-dependent phenotype.

The protective effects of GLP-1RA we observed support this two-stage model. The finding that the initial Kp population was higher in GLP-1RA-treated *db/db* mice was surprising but comports with a model wherein the founding population is more rapidly shed from the gut and therein is detectable in shed feces. The rapid decrease in gut density during days 1-3 of these experiments indicates that Kp is being shed faster than is replicates, and thus, suggests that GLP-1RA protects against the first stage of colonization resistance failure. Additionally, we observed a modest reduction in gut inflammation associated with the GLP-1RA-dependent reduction in Kp density during days 4-7. This may indicate that the initial restoration of colonization resistance and/or reduction in inflammation driven by GLP-1RA is sufficient to prevent the feed-forward mechanism that amplifies Kp colonization. Given that GLP-1RAs are known to reduce appetite, slow gut motility, and reduce inflammation, the effects of these drugs on colonization resistance are likely to be multifactorial. Defining how nutrient delivery, intestinal transit, microbial metabolic activity, and the inflammatory environment interact across these stages will be important for understanding why diabetes predisposes to opportunistic infection and how host-directed therapies such as GLP-1RAs restore resistance.

Despite the strengths of this study, we acknowledge that several limitations warrant consideration. *db/db* mice are an extreme model of T2D with both LEPR receptor alleles disrupted; thus, we may be testing larger effects than what occurs in the natural development of diabetes in humans. Only one major Kp strain (KPPR1) was used in this study, and future studies should expand to include additional Kp strains to determine whether these findings are broadly applicable. Although we explored several mechanisms underlying the enhanced dissemination phenotype, we did not pinpoint a single factor that explained the loss of colonization resistance. Future work should aim to further investigate the mechanisms underlying this loss of colonization resistance, as well as utilize clinical cohorts of T2D patients to determine whether these findings recapitulate human disease. Nonetheless, these findings establish a framework for defining how metabolic disease destabilizes colonization resistance and how this can be pharmacologically reversed by GLP-1RAs.

## Methods

### Ethics statement

This study was performed strictly in accordance with the recommendations in the *Guide for the Care and Use of Laboratory Animals*^46^. The Indiana University Institutional Animal Care and Use Committee approved this research (protocols #22114 and #25101, PI: Jay Vornhagen).

### Material, media, and bacterial strains

All chemicals and reagents were purchased through Sigma-Aldrich unless otherwise indicated. *K. pneumoniae* strains were cultured in Luria-Bertani (LB, Miller Broth, Thermo Fisher Scientific) at 37° C with shaking or at 27° C on LB-agar with appropriate antibiotics. A complete list of strains used for this study can be found in **Table 1**.

**Table 1.** Bacterial strains used in this study.

| ***JV Number*** | ***Species*** | ***Strain*** | ***Source*** |
|---|---|---|---|
| *JV1* | *Klebsiella pneumoniae* | KPPR1 | <sup>37</sup> |
| *JV432* | *Klebsiella pneumoniae* | KPPR1Δ*gltA* | <sup>35</sup> |
| *JV654* | *Klebsiella pneumoniae* | KPPR1S | <sup>37</sup> |
| *JV712* | *Klebsiella pneumoniae* | KPPR1 *fucK*::Himar1 | <sup>47</sup> |
| *JV713* | *Klebsiella pneumoniae* | KPPR1 *narI2*::Himar1 | <sup>47</sup> |
| *JV714* | *Klebsiella pneumoniae* | KPPR1 *ilvD*::Himar1 | <sup>47</sup> |
| *JV715* | *Klebsiella pneumoniae* | KPPR1 *fadD*::Himar1 | <sup>47</sup> |
| *JV716* | *Klebsiella pneumoniae* | KPPR1 *frdA*::Himar1 | <sup>47</sup> |
| *JV717* | *Klebsiella pneumoniae* | KPPR1 *galK*::Himar1 | <sup>47</sup> |
| *JV718* | *Klebsiella pneumoniae* | KPPR1 *metA*::Himar1 | <sup>47</sup> |
| *JV719* | *Klebsiella pneumoniae* | KPPR1 *trpE*::Himar1 | <sup>47</sup> |
| *JV720* | *Klebsiella pneumoniae* | KPPR1 *nagB*::Himar1 | <sup>47</sup> |

### Kp gut colonization model

Eight- to 10-week-old BKS.Cg-*Dock7^m^*+/+*Lepr^db^*J (*db/db*) and age-matched BKS.Cg-*Dock7^m^-*/+*Lepr^db^*J (*db/+*)^48^, C57BL/6J, or C57BLKS/J (used for streptozotocin and high-fat diet experiments) were used for the colonization model, as previously described with minor modifications^24, 35^. Where indicated, drinking water was supplemented with 0.5 g/L ampicillin sodium salt with or without 1g/L neomycin trisulfate salt hydrate for either 3 or 7 days prior to inoculation and throughout the experiment. Overnight Kp cultures were pelleted, resuspended, and diluted in sterile phosphate-buffered saline (PBS). A pre-inoculation fecal pellet was collected from each mouse immediately before inoculation with 10^8^ CFU Kp in 250 μL. Fecal pellets were collected, weighed, and homogenized in sterile PBS daily for CFU monitoring. After indicated experimental timing, mice were euthanized and relevant tissues were processed as with the fecal pellets. Tissue homogenates were dilution plated on LB-agar to determine Kp load. All animals were monitored daily for signs of distress, including hunched posture, ruffled fur, decreased mobility, and dehydration, and euthanized if they exhibited excess distress. Groups were not blinded due to gross phenotypic differences between mice.

#### Diabetes-associated physiological changes experiments

PBS containing 100 mM citric acid was delivered intraperitoneally with 50 mg/kg streptozotocin (Thomas Scientific #C973U47) daily for 5 days. A dose of glucose was additionally injected in mice receiving streptozotocin to prevent hypoglycemia. Pre-inoculation serum insulin (Mercodia 10-1247-01) and non-fasting blood glucose (Alpha Trak 3) were tested on the first and last day of injections via tail biopsies, with analgesia (topical bupivacaine and subcutaneous carprofen 5 mg/kg) administered immediately after biopsy. Mice were inoculated with Kp on the final day of treatment.

Experimental diets were sourced from Inotiv. Experimental diet TD.06414 contains 60% calories from fat, 21% calories from carbohydrates, and 18% calories from protein. Control diet TD.08806 contains 10% calories from fat, 69% calories from carbohydrates, and 20% calories from protein. Fresh food pellets were given weekly for 4 weeks, and these diets were maintained after Kp gavage. Pre-inoculation treatment blood collections were performed as before, and mice were weighed twice weekly.

#### GLP-1RA treatment

Sterile saline containing 0.5% DMSO was delivered subcutaneously with 0.3 mg/kg [73 nmol/kg] semaglutide (Cayman Chemical 40231) twice weekly for 4 weeks prior to Kp gavage, and this schedule was maintained after Kp gavage. Pre-inoculation blood collections were performed as before, and mice were weighed twice weekly.

### 16S rRNA gene sequencing and data processing

Microbial community composition was profiled by sequencing the V4 region of the 16S rRNA gene from fecal samples collected prior to inoculation and large intestinal samples collected 48 hours post-inoculation. Samples were extracted using the Qiagen DNeasy 96 PowerSoil Pro QIAcube HT Kit (#47021). Prior to extraction, samples were lysed using MagMAX Microbiome bead beating tubes. Amplicon libraries were prepared using the Zymo Quick-16S Plus NGS Library Prep Kit (#D6421), which uses unique dual indexes, and samples were sequenced on an Illumina NextSeq2000 platform using a 600-cycle flow cell kit to produce 2×300 bp paired reads (SeqCoast Genomics, Portsmouth, NH, USA). Samples that failed the initial PCR step but were successfully amplified after repeating the PCR step. Historical mouse fecal 16S rRNA gene sequences were downloaded from the NCBI Sequence Read Archive BioProject PRJNA464397, respectively. Demultiplexed paired-end FASTQ files were processed using mothur^46^ following a modified MiSeq SOP^47^. Briefly, paired reads were merged, and sequences with ambiguous bases were removed, with additional length filters applied (maxlength=750) to accommodate differences in read length between sequencing runs. Reads were dereplicated, and sequences were aligned to the SILVA reference alignment (v132)^48^. Taxonomic classification was performed using the RDP training set (trainset18_062020) with an 80% bootstrap cutoff, and non-bacterial lineages (chloroplast, mitochondria, archaea, eukaryota, unknown) were removed. Feature tables and taxonomy were generated at the 0.03 distance level by taxonomy-aware splitting and clustering, and consensus taxonomies were computed for OTUs.

### 16S rRNA gene sequencing data analysis

OTU tables were imported from mothur shared files and merged with sample metadata. To control for uneven sequencing depth, samples were rarefied by subsampling to the lowest-depth sample (3,793 reads) per sample^49^, and downstream community analyses were performed on the resulting subsampled data. Relative abundances were calculated per sample and summarized across taxonomic ranks by summing counts within each rank and converting to percent relative abundance. Inverse Simpson indices were computed from the subsampled OTU table. For predictive models linking microbiome composition to colonization density, training was iterated across several combinations of hyperparameters^10^, wherein the hyperparameter combination that resulted in optimal training performance was used as the final model. This was iterated 100 times, using different random sample sets to train and test the model. The change in Root Mean Square Error (RMSE) was calculated for all taxa included (OTU relative abundance > 0.5%) in the training data.

### Gut metabolic environment assays

For metabolite measurement and pH, pre-inoculation fecal pellets were collected over three days, and samples were pooled by individual animal. These fecal pools were homogenized, and a slurry was created by adding 2:1 water: fecal material.

#### pH measurement

The pH of the fecal slurry was read (OHAUS Micro pH electrode 01-922-074) and solids were then removed via gentle centrifugation (500 *rcf* x 3 minutes).

#### SCFA quantification

HPLC grade water and aniline were purchased from Millipore-Sigma (Burlington, MA, USA). HPLC grade acetonitrile and formic acid (98%) were purchased from VWR (Radnor, PA, USA). Short-chain fatty acids and *N-*(1-Naphthyl)ethylenediamine (EDC) were purchased from ThermoFisher Scientific (Waltham, MA, USA), while the d5-propionic acid was purchased from Cayman Chemical (Ann Arbor, MI, USA).

Fecal slurry samples were mixed with 400 uL of cold methanol to equal 80%. Samples were sonicated, vortexed and placed in −80 °C freezer for 5 minutes. Solids and protein were pelleted via centrifugation at 5,000 *g* for 10 minutes at 4 ℃ and the supernatant was carefully collected into LC-MS vials. 100 uL 50x dilutions were prepared and derivatized with aniline (5 uL, 2.4 M) via EDC (5 uL, 1.2 M). Samples were kept on ice and vortexed every 20-30 minutes for 2 hours and derivatization reaction was halted with 2.5 uL of 2.4 M formic acid. Samples were diluted to a final dilution of 10,000 x and spiked with d5-propionanilide to a final concentration of 50 nM.

LC-MS/MS experiments were carried out at the Lipidomics and Metabolomics Core Facility at Virginia Commonwealth University. Chromatographic separation was performed on a SCIEX ExionLC AE system (SCIEX, Marlborough, MA, USA) using an Accucore Vanquish C18+ (150 mm x 2.1 mm x 1.5uM; ThermoFisher Scientific, Waltham, MA, USA) maintained at 40 °C with an autosampler temperature of 4 °C. Mobile phase A was water with 0.1% formic acid and mobile phase B was 100% acetonitrile with 0.1% formic acid. The gradient was applied with a flow rate of 0.2 mLs/min and was as follows: 10% B to 56% B over 10 mins, 10-10.5 mins up to 100% B, 10.5-12.5 mins maintained at 100% B to wash, 12.5-13 mins 100% B to 10% B, maintained at 10% B for 8 mins for equilibration.

Mass spectrometric detection was performed using a SCIEX 7500+ system (SCIEX, Marlborough, MA, USA), equipped with an OptiFlow Pro ESI source operated in positive mode. Source parameters were as follows: spray voltage 5500 V, source temperature 450 °C, ion source gas 1 40psi, ion source gas 2 60 psi, curtain gas 50 psi, and CAD gas 9. MRM transitions and their MS/MS parameters are seen in **Table 2** below.

**TABLE 2.**
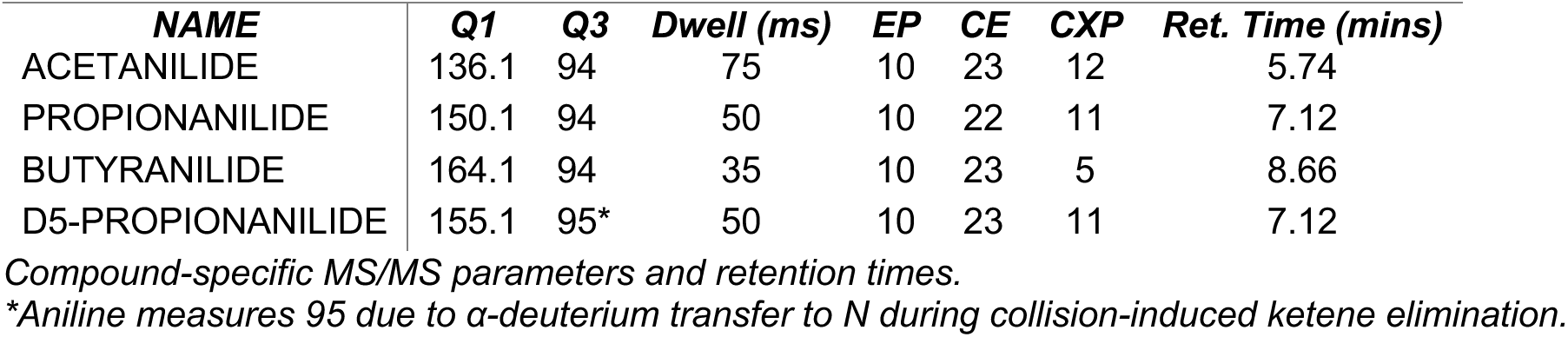
MS/MS PARAMETERS.

| ***NAME*** | ***Q1*** | ***Q3*** | ***Dwell (ms)*** | ***EP*** | ***CE*** | ***CXP*** | ***Ret. Time (mins)*** |
|---|---|---|---|---|---|---|---|
| ACETANILIDE | 136.1 | 94 | 75 | 10 | 23 | 12 | 5.74 |
| PROPIONANILIDE | 150.1 | 94 | 50 | 10 | 22 | 11 | 7.12 |
| BUTYRANILIDE | 164.1 | 94 | 35 | 10 | 23 | 5 | 8.66 |
| D5-PROPIONANILIDE | 155.1 | 95* | 50 | 10 | 23 | 11 | 7.12 |

*\*Aniline measures 95 due to α-deuterium transfer to N during collision-induced ketene elimination.*

SCIEX OS 4.2 was used for system control, data acquisition and processing. Calibration curves were generated by linear regression of analyte-to-internal standard peak area ratios versus analyte concentration. Data was normalized via dilution factor and fecal matter weight.

#### LCN2 quantification

LCN2 was measured in pre-inoculation fecal pellets using BioLegend’s LEGEND MAX Mouse NGAL (Lipocalin-2) ELISA Kit (#443707), according to the manufacturer’s instructions. Samples were processed as described in^49^. Briefly, each 50 mg sample was brought to a final concentration of 100 mg/mL in 1 x PBS containing 0.1% Tween-20 (500 µL final volume), then vortexed vigorously for 1 min and centrifuged at 11,000 *g* for 10 min. The supernatant was collected and assayed undiluted.

#### Ex vivo competition

For *ex vivo* competitions, WT (KPPR1S) and mutant strains (**Table 2**) were mixed 1:1 and inoculated into the filter-sterilized homogenate of large intestinal contents that was normalized to a final protein concentration of 0.01 g/L. Output was serially diluted after 24 hours of anaerobic growth and plated on streptomycin 0.5 g/L (selects KPPR1S) and kanamycin 0.04 g/L (selects mutant) to assess bacterial load and competitive index.

#### Ex vivo growth curves

KPPR1 was cultured overnight then diluted to an OD600 of 0.01 into the filter-sterilized homogenate of large intestinal contents that was normalized to a final protein concentration of 0.1 g/L. Cultures were incubated at 37 °C with aeration and OD600 readings were taken every 15 min using a BioTek microplate reader with Gen5 software (Version 3.12.08, BioTek, Winooski, VT) for 24 hours. Area under the curve analysis was used to quantify differences in growth, as in^50^.

### GLP-1RA growth curves

KPPR1 was cultured overnight then diluted to an OD600 of 0.01 in LB broth. Semaglutide (GLP-1RA) was added to the culture at final concentrations of 100 µM, 200 µM, or 400 µM. Vehicle-control cultures received an equivalent volume of DMSO. Cultures were incubated at 37 °C with aeration and OD600 readings were taken every 15 min using a BioTek microplate reader with Gen5 software (Version 3.12.08, BioTek, Winooski, VT) for 24 hours. Area under the curve analysis was used to quantify differences in growth, as in^50^.

### Statistical analyses

All analyses were performed in RStudio/2026.01.0+392 “Apple Blossom”^50^. The R packages used for the above analyses were ggtext^56^, ggplot2^57^, glmnet^58^, glue^59^, hmisc^51^, MASS^52^, mikropml^61^, readxl^66^, scales^67^, survminer^53^, tidyverse^68^, and vegan^69^. Group comparisons were evaluated using Student’s *t-*test, Kruskal-Wallis, or ANOVA with Tukey HSD post-hoc testing on log10-transformed metrics when appropriate.

## Data availability

All new sequencing data generated in this study have been deposited in the Sequence Read Archive (SRA) database under accession PRJNA1117449. All other source data are available in **Supplementary Dataset 1**.

## Acknowledgments

The authors would like to acknowledge the members of the Holmes and Vornhagen labs for their feedback on this study.

## Contributions

Conceptualization: JV

Methodology: KT, JV

Investigation: All authors

Visualization: JV

Funding acquisition: JV

Project administration: JV

Supervision: JV

Writing – original draft: NLA, KT, LS, JV

Writing – review & editing: All authors

## Use of AI

ChatGPT was used after drafting this manuscript for grammar and clarity improvements.

## Supplementary information

**Supplementary Figure 1.**
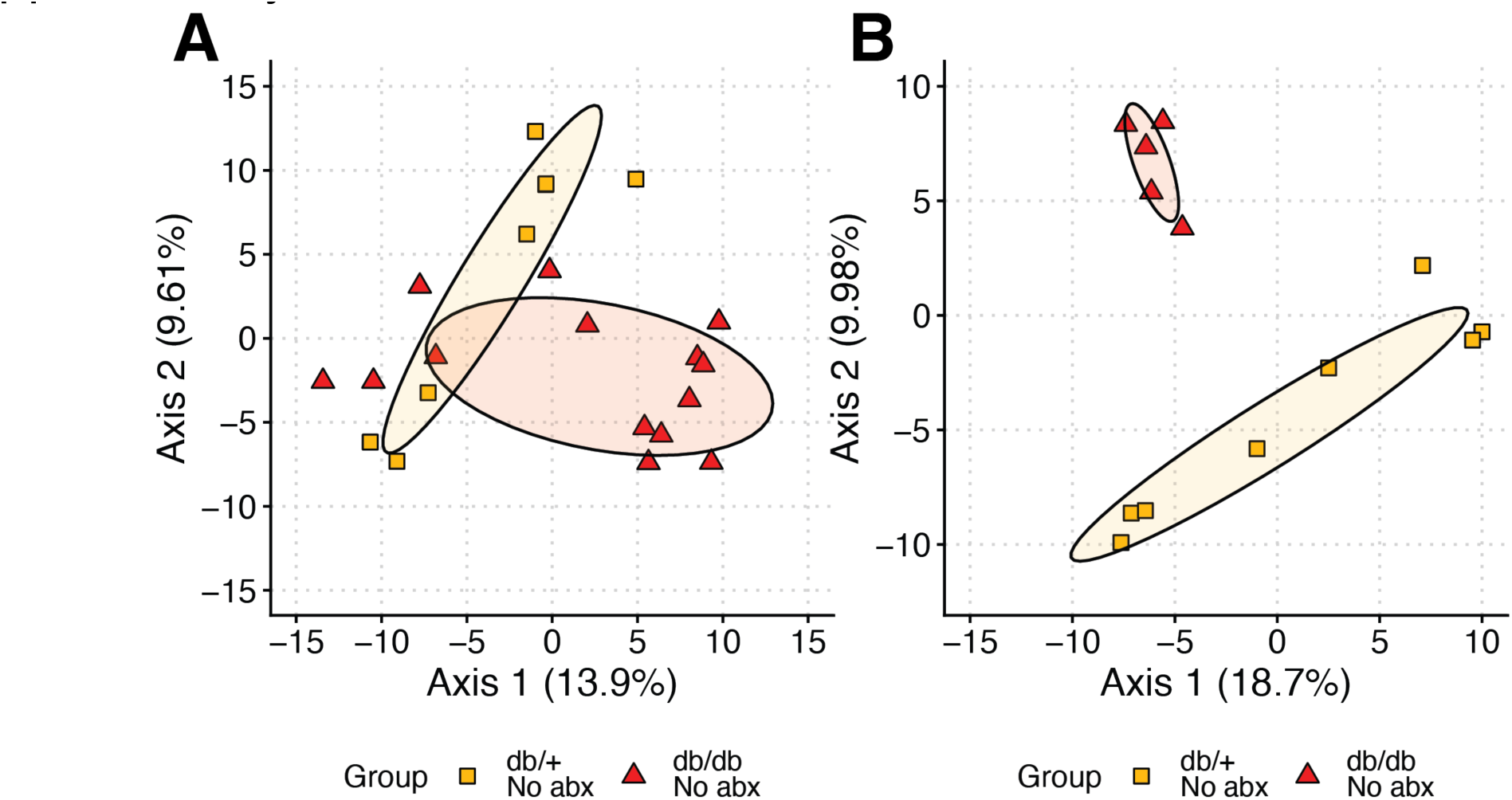
Gut microbial community structure differs between *db/+* and *db/db* mice at the barrier level. Pre-inoculation fecal pellets from BKS.Cg-*Dock7^m^* +/+ *Lepr^db/db^*/J mice (“*db/db*”) and BKS.Cg-*Dock7^m^* −/+ *Lepr^db/+^*/J (“*db/+*”) from Figure 1 were subjected to 16S rRNA gene sequencing to determine differences in fecal microbiome community structure. Robust Aitchison distance was used to assess the difference in β-diversity between genotypes, stratified by barrier em08 (**A**, n = 5-9 per group, PERMANOVA *p*-value = 8.9 × 10^−3^, 1,000 permutations) and mp16 (**B**, n = 8-15 per group, PERMANOVA *p*-value = 4.99 × 10^−3^, 1,000 permutations). Each datapoint represents a single animal.

**Supplementary Figure 2.**
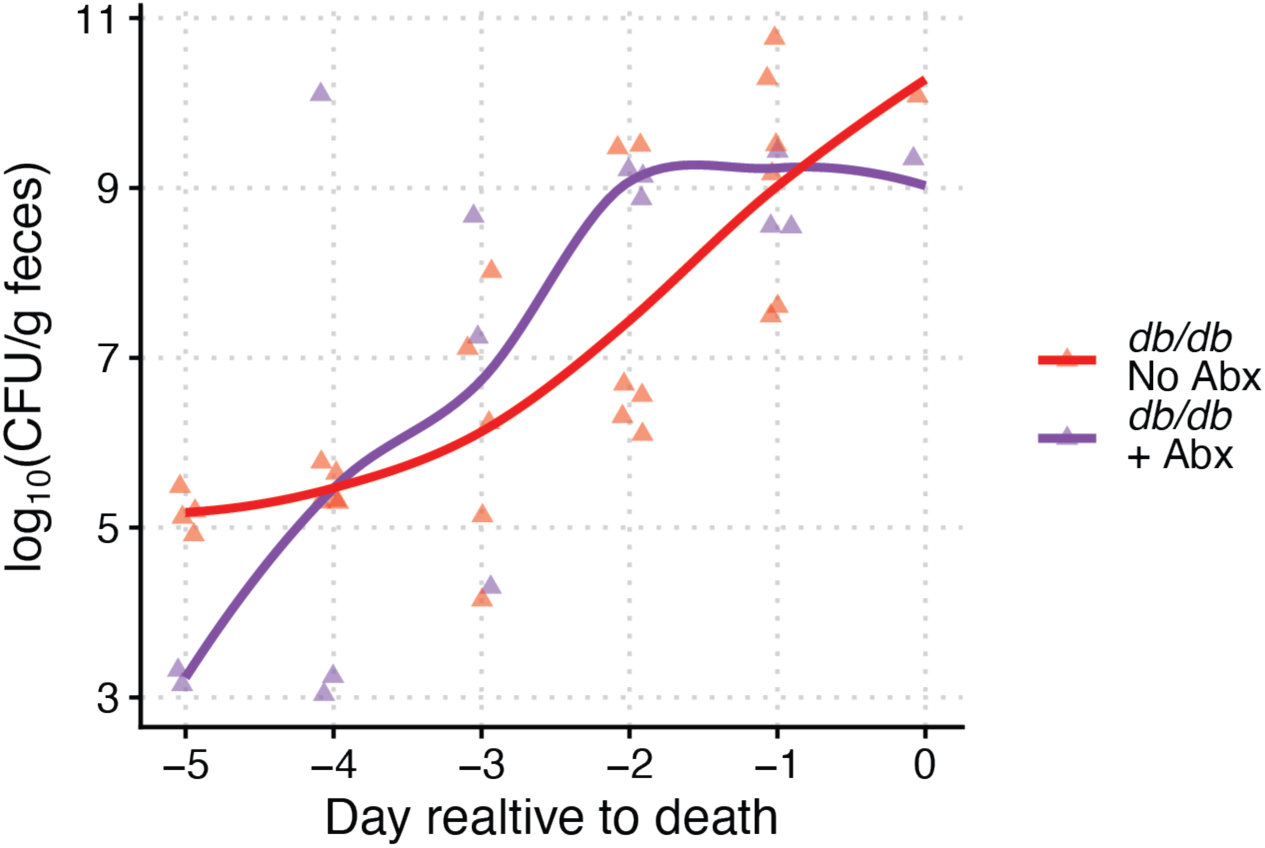
Gut Kp expansion precedes mortality in *db/db* mice. Kp density from *db/db* mice that died in Figure 2 was ordinated to the day prior to death event.

**Supplementary Figure 3.**
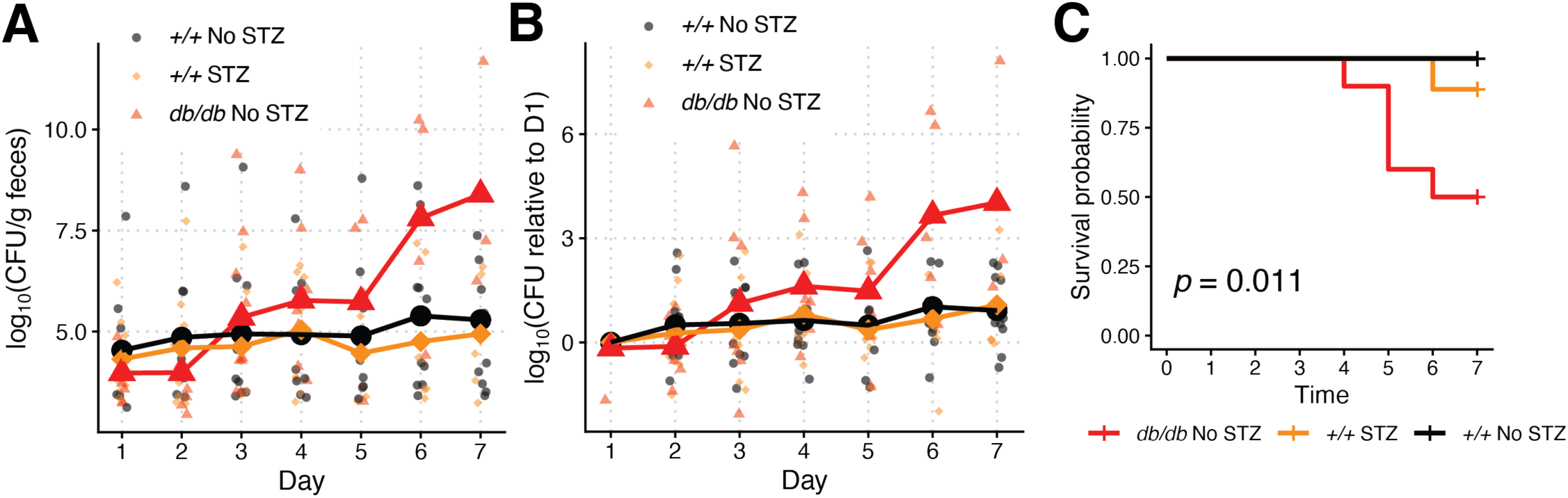
Streptozotocin treatment does not lead to colonization resistance failure. +/+ mice were mock or streptozotocin treated for a week (N = 10/group). Untreated *db/db* mice were included as a reference group (N =10). Then 10^8^ CFU KPPR1 was orally inoculated, and fecal density (**A**), colonization resistance (fecal density normalized to day 1, **B**), and survival (**C**) was monitored daily for 7 days. For **A-B**, each data point represents an individual sample and large symbols and lines represent the dataset means. For **C**, Log-Rank Test was used to test differences in survival.

**Supplementary Figure 4.**
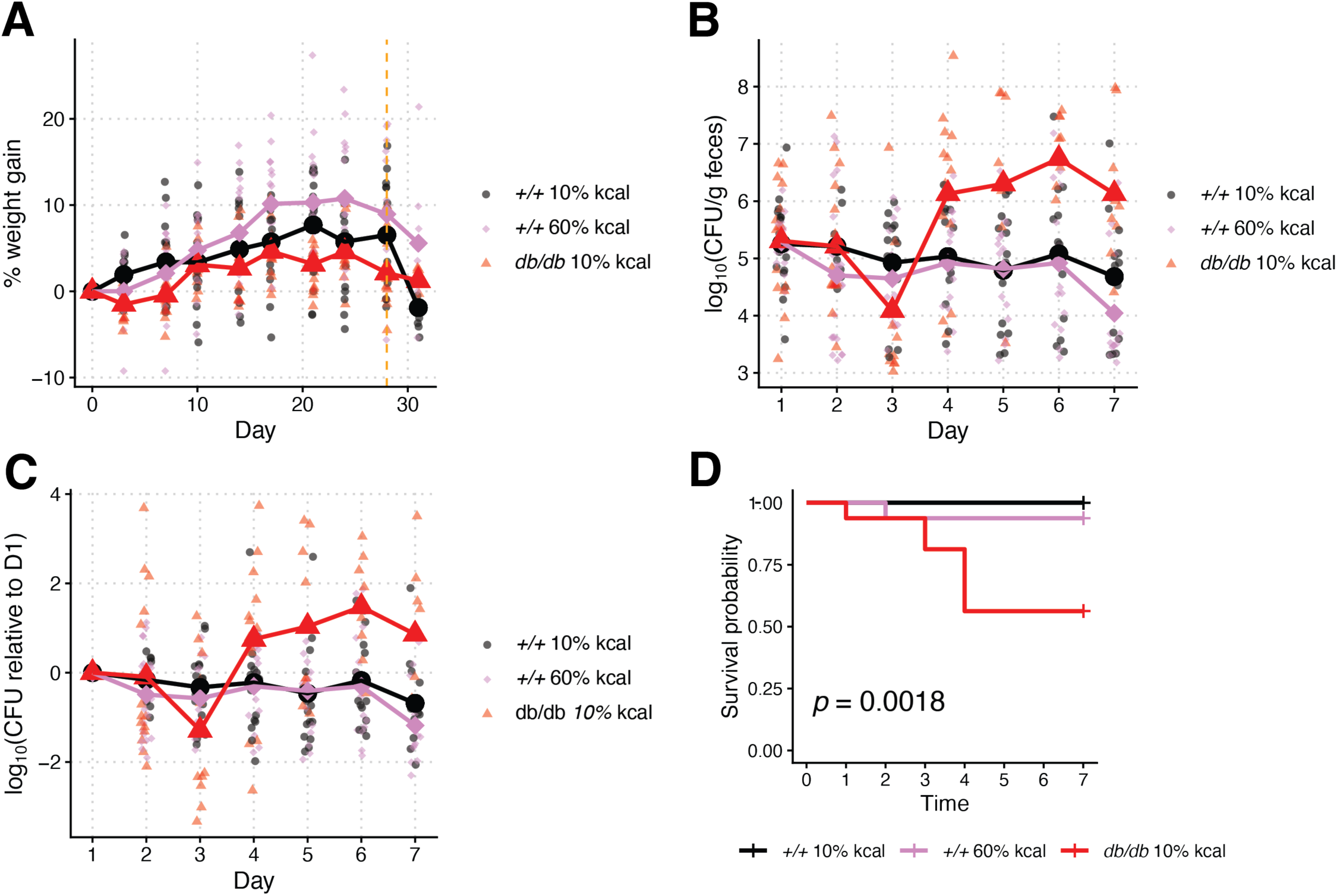
Short-term high fat diet treatment does not lead to colonization resistance failure. +/+ mice were fed a 10% or 60% kcal fat diet for a four week (N = 16/group). A 10% kcal fat diet fed *db/db* group was included as a reference (N = 16). Weight was monitored throughout the experiment (**A**). After four weeks of feeding (orange line in **A**), 10^8^ CFU KPPR1 was orally inoculated, and fecal density (**B**), colonization resistance (fecal density normalized to day 1, **C**), and survival (**D**) was monitored daily for 7 days. For **A-C**, each data point represents an individual sample and large symbols and lines represent the dataset means. For **D**, Log-Rank Test was used to test differences in survival.

**Supplementary Figure 5.**
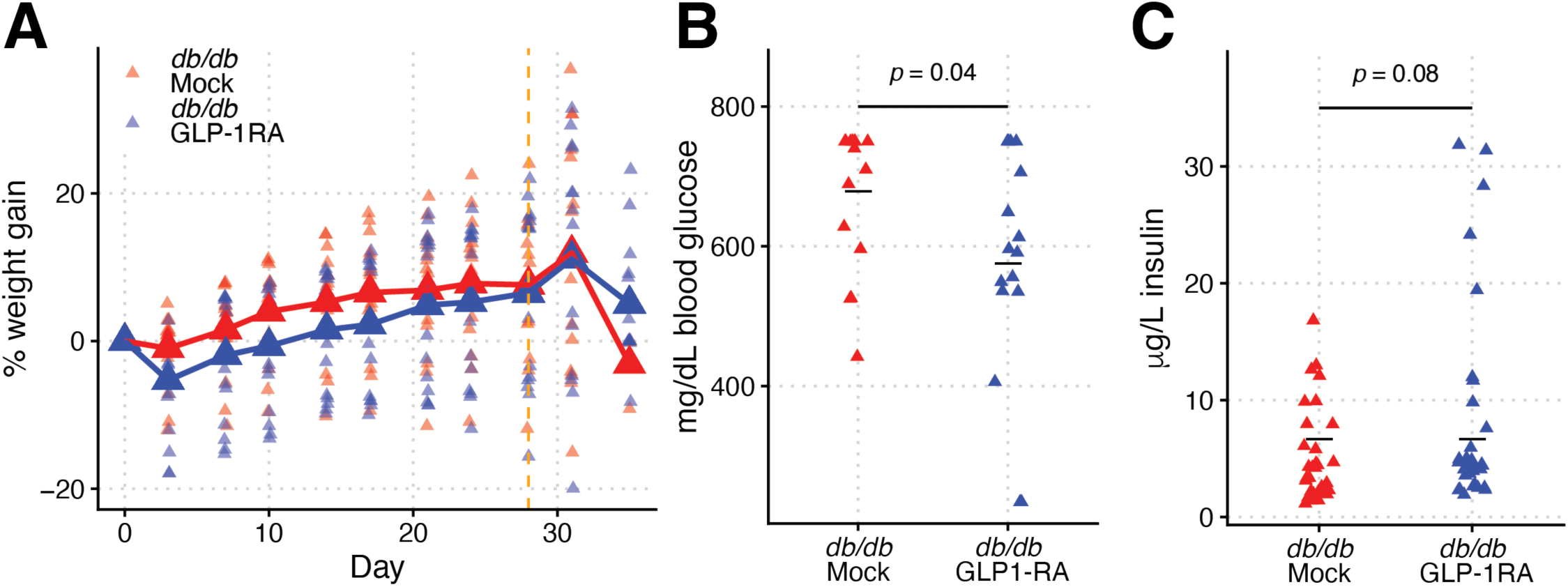
Impact of GLP-1RA treatment on *db/db* biometrics. *db/db* mice were mock or GLP-1RA (semaglutide, 0.3 mg/kg [73 nmol/kg]) treated twice weekly for 4 weeks (N = 20/group). Weight was monitored throughout the experiment (**A**), and blood glucose (**B**) and insulin (**C**) were measured at the day of KPPR1 inoculation (orange dashed line in **A**). For **A-C**, each data point represents an individual sample, large symbols and lines represent the dataset means, and *p*-values indicate Student’s *t-*test.

**Supplementary Figure 6.**
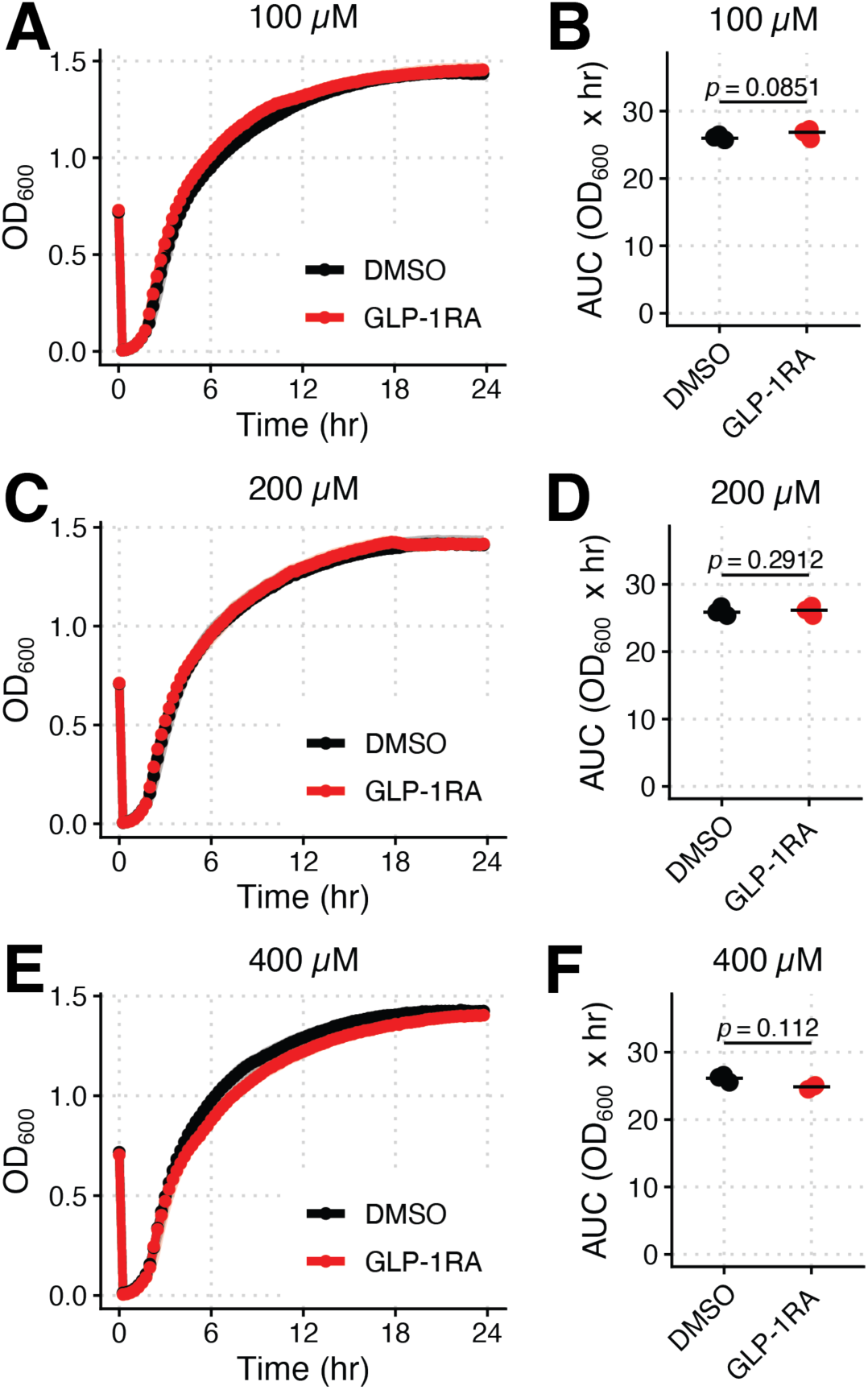
GLP-1RA is not antimicrobial against Kp. KPPR1 was inoculated into LB broth with 100, 200, or 400 μM GLP-1RA or equivalent volumes of DMSO (N = 3). Growth was monitored for 24 hours (**A, C, E**) and summarized as area under the curve (AUC, **B, D, F**). Each data point represents a biological replicate, lines represent the dataset medians (**A, C, E**) or means (**B, D, F**), and *p*-values indicate Student’s *t-*test.

